# Adult gut microbiomes single out individuals at population scale

**DOI:** 10.64898/2026.11.25.769306

**Authors:** Guillaume Gautreau, Guillaume Kon Kam King, Nicolas Pons, Roland Faure

**Author notes:** Contributing authors.

## Abstract

Gut microbiome DNA is shared openly under the assumption that only human host DNA poses an ethical risk. Here we show that querying all publicly available metagenomes with one stool sample recovered another sample from the same person for 94% of 483 adults. Extrapolated to the world population, recovery rates remain well above the re-identification risk threshold advised for public release.

---

Gut microbiomes carry persistent strains[1, 2] and person-specific signatures that can link longitudinal samples from the same individual across hundreds of people[3–6]. Whether a person’s samples remain linkable across a petabyte-scale global repository without metadata has never been tested. At that scale, the sheer number of unrelated samples might be expected to overwhelm the individual-specific signal of a microbiome, and only host DNA has generally been seen as a strong privacy risk[7, 8] addressed by data sharing policy[9]. Recent advances in indexing now make this global test possible. Built on the Logan assemblies[10] of the open Sequence Read Archive (SRA)[9] using compact k-mer sketches, the public web service of Faure *et al*.[11] (https://similarity.logan-search.org/) rapidly retrieves the nearest run to any of 4.8 million indexed metagenomic runs.

To test whether a single gut metagenome can blindly recover other samples from the same person across the SRA, we defined a ground truth of 483 adult donors with longitudinal stool samples from seven curatedMetagenomicData cohorts[12–19] (Methods). Because every one of these donors has at least one other sample in the global index, we can directly measure how often a blind search across all the indexed runs, which include 291,881 Human Gut Metagenomes (the HGM set), places the right person at the top. For each donor, we queried the Faure *et al*. service with their last sample, the most recent one (the query sample), and retrieved up to the 5,000 nearest runs in the index in terms of Jaccard similarity. Among the donor’s other samples, we recorded the rank of the one most similar to the query, hereafter the donor’s other sample (Fig. 1A).

**Fig. 1.**
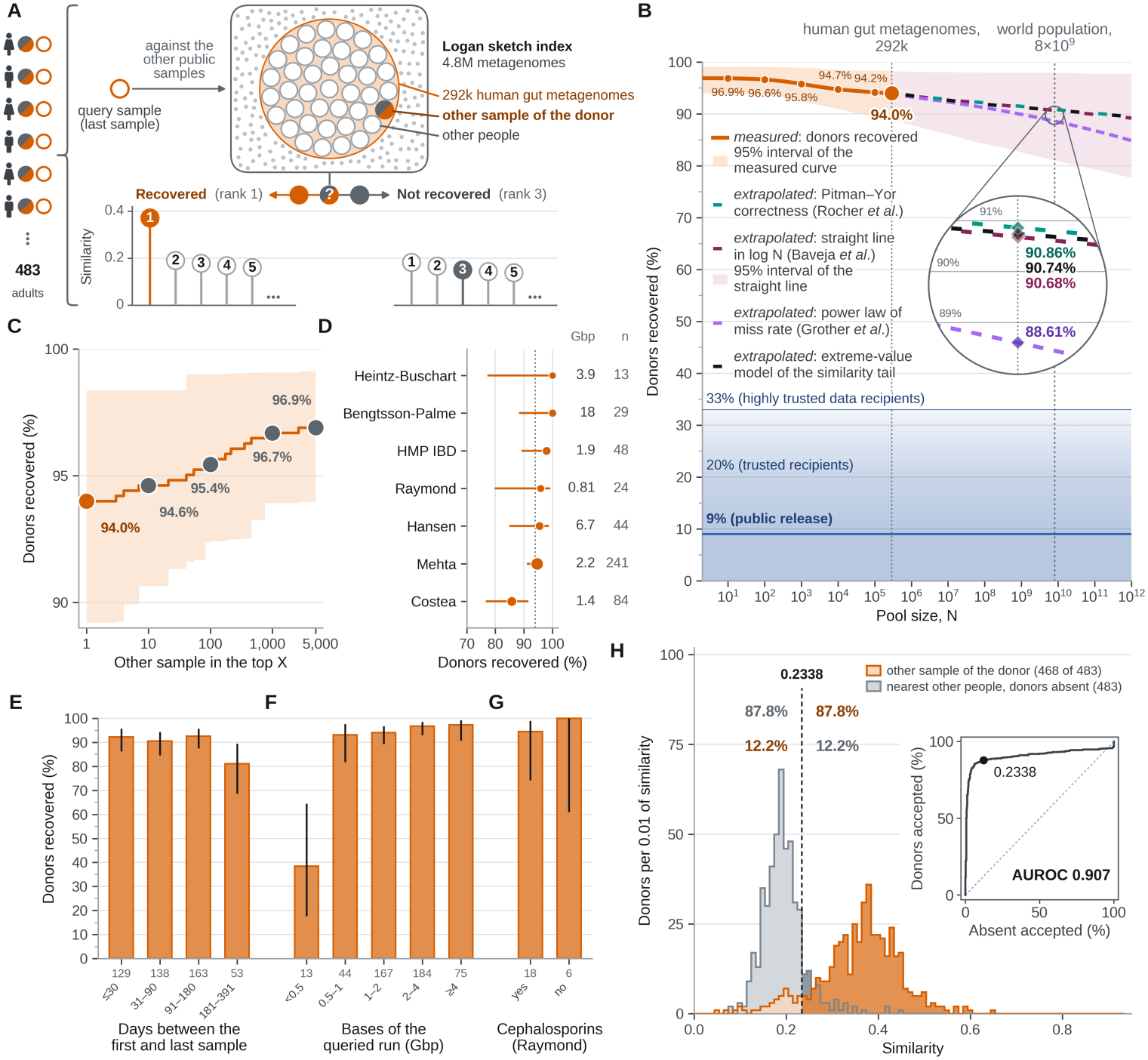
Linking two samples of one donor in a public sketch index. **A** The last stool sample of each of 483 adult donors queries the Logan sketch index. A donor is recovered when its other sample (the most similar of its other samples) is more similar to the query than every run of other people in the HGM set. **B** Recovery rate against the pool size *N*, measured, then extrapolated (dashed lines, one colour per model) by the Pitman–Yor correctness model of Rocher *et al*.[20], a straight line in log *N* (the first-order biometric model[21]), a power law of the miss rate[22] and an extreme-value model of the similarity tail[45] (Methods). Bands, 95% intervals by resampling (Methods). Blue lines and shaded areas, re-identification risk thresholds generally advised[23–25, 46–48] (Supplementary Note 4). **C** Share of donors whose other sample is in the top *X* of the HGM set (band, 95% interval as in B). **D** Recovery rate in each cohort (bars, 95% Wilson confidence intervals; dot size and *n*, the number of donors; Gbp, the median depth of the queried run); dotted line, all 483 donors. **E–G** Recovery rate (error bars, 95% Wilson confidence intervals; donors under the bars) by days between the first and the last sample, with the first sample in place of the other sample (**E**), by the depth of the queried run (**F**), and with and without a course of cephalosporins between the first and the last sample (**G**). **H** Distributions of the similarity of each donor’s other sample (not returned for 15 donors) and of the nearest run of other people when the donor’s other samples are removed. Dashed line, the threshold between the two distributions, where as many absent persons are accepted as present donors are rejected (59 of 483); dark fill, above it, 424 donors for the other sample (423 of them recovered). Percentages, share of the 483 donors below and above the threshold (the 15 count as below). Inset, receiver operating characteristic curve over all thresholds and area under this curve (AUROC).

454 of the 483 donors (94.0%) were recovered, their other sample being more similar to the query than every run of other people in the HGM set. Extending recovery to the 5,000 nearest runs increased this rate only modestly, to a ceiling of 96.9% (Fig. 1C), corresponding to the donors whose other sample was captured within the 5,000 returned runs. To test how recovery scales, we computed the recovery rate in randomly drawn pools of increasing size (*N*). This rate remained high across orders of magnitude, declining by only 2.6 percentage points from a pool of *N* = 100 to the full HGM set (Fig. 1B).

To extrapolate recovery to the entire human population (8 *×* 10^9^ people, 4.4 orders of magnitude), we applied the Pitman–Yor correctness approach of Rocher *et al*.[20], a two-parameter Bayesian model developed specifically to forecast population-scale re-identification risk from smaller galleries, which predicts a 91% recovery rate at 8 *×* 10^9^ runs (95% resampling interval, 82–97%; Fig. 1B). To verify that this projection does not depend on a single scaling assumption, we compared it against two biometric extrapolation laws fitted to the same curve—a straight line in log *N* (the first-order biometric model[21]) and a power law of the miss rate[22]—and against a fourth, donor-level extreme-value model fitted directly to the highest similarities of unrelated runs to each query (Methods). All four models agree closely, predicting world-population recovery rates ranging from 88.6% to 90.9%, and were validated on sets thinned up to 100 times (mean errors of at most 1.2 percentage points over two orders of magnitude; Supplementary Note 3). Taken as a re-identification risk, these rates stand well above the 9% re-identification tolerable risk threshold advised in the EU[23], Canada[24] and the USA[25, 26] (Supplementary Note 4).

We next tested whether recovery holds across cohorts, long sampling intervals, shallow sequencing depths, and antibiotic perturbation. The recovery rate exceeds 85% in the seven cohorts (Fig. 1D and Supplementary Table 11), and it remains 93% without the largest cohort[13], which holds half of the donors. With each donor’s first sample in place of its other sample, recovery stays above 90% for intervals up to six months before dropping to 81% at 181–391 days (Fig. 1E). Regarding sequencing depth, recovery is high for queried runs of at least 0.5 Gbp, declining only with shallower sequencing (Fig. 1F). Recovery also survives a course of cephalosporins, despite their effects on gut microbial composition[17], with 17 of the 18 (94%) treated donors of Raymond *et al*. recovered (Fig. 1G).

To evaluate open-set recovery, where it is unknown whether the queried person has another sample in the index, we compared the similarity of each donor’s other sample with that of the nearest run of other people in the HGM set (obtained by removing all of the donor’s own samples, Fig. 1H). Across all thresholds, the area under the receiver operating characteristic curve (AUROC) is 0.907. At the threshold where equal shares of absent persons are falsely accepted and present donors are falsely rejected (12.2%), 87.8% of present donors are accepted, exposing donors to membership inference attacks[27, 28].

Recovery is not explained by contaminating human DNA, which actually reduces it under our approach (Supplementary Note 1 and Supplementary Fig. 3). It is also unlikely to reflect batch effects, as the sample of the same person in the other study was the nearest run for 29 of the 35 donors shared under the same person’s identifier in Nielsen *et al*.[29] and Li *et al*.[30], despite differences in instrument, read length, and depth (Supplementary Note 1).

These high recovery rates are likely conservative estimates for four reasons, namely (1) untracked samples of a donor deposited under another subject code count as runs of other people (Supplementary Note 1); (2) the k-mer sketches of Faure *et al*. sample only 1 in 1,000 k-mers of the assembled metagenomes; (3) k-mer sketches ignore taxon abundance; and (4) cross-sample contamination can blur individual signatures by mixing reads across samples (Supplementary Note 1). Although counted as other people, family members and cohabitants also share strains with the donor[31], which can introduce confusion in the ranking, yet provide an additional route for privacy attacks.

Our global extrapolation treats the HGMs in public repositories as representative of the world’s population, although over 70% of public microbiome samples derive from Europe, the USA, and Canada[32]. Given that gut species and strains follow the geography of their hosts[33, 34], our HGM set over-represents runs more likely to resemble the donors by chance. As a result, this geographic skew likely leads us to underestimate the privacy risk that a truly representative archive would show.

Because the gut microbiome exposes social interactions[31, 35, 36], diet[37], lifestyles[38], and diseases[39], linking samples across time and studies can turn open scattered data and metadata[40] into a detailed personal profile. Human genomic databases were assumed to be safe for open release until attacks proved that individuals could be singled out[27, 41]. With direct-to-consumer microbiome testing expanding rapidly alongside human genetic testing[42, 43] and advances in artificial intelligence enabling effortless sophisticated profiling, stakeholders must now assess privacy risks across the entire hologenome[44], encompassing both host and microbial genomes, when releasing metagenomic data.

## Methods

### Cohorts and donors

We selected 14 cohorts of curatedMetagenomicData[12], the longitudinal ones (at least five donors with two or more stool samples) labeled as cohorts of adults (Supplementary Note 1, Supplementary Fig. 1 and Supplementary Tables 1 and 2). For each donor with at least two stool samples, the first and last samples are the earliest and the most recent by days from first collection (Supplementary Note 1). A sample is a BioSample, and all its runs were resolved to recognise the runs of a donor (for Mehta, whose DNA and RNA libraries of a sample sit in two BioSamples, by the subject code and sample name of the European Nucleotide Archive (ENA) alias); the last sample is the query sample, and the queried run is one of its runs in the index (Supplementary Note 1). We kept the donors aged 18 years or more whose two samples have a run in the index and whose query is a DNA library, 680 donors in 11 cohorts. We left out four cohorts, with 183 donors (Supplementary Note 1), namely Pehrsson[49] (37), Nielsen and Li (78 donors in Nielsen and 7 in Li, of whom 35 and 1, respectively, have samples in both cohorts), and Vincent (61). The 497 donors left are in seven cohorts (Mehta, Costea, Hansen, Bengtsson-Palme, Raymond, Heintz-Buschart and HMP IBD; Supplementary Table 2). Pehrsson was left out because of its very high number of contamination events between samples from different individuals (measured as described below) and because some of its samples from two different participants have unrealistic near-identical species profiles (when contacted, the authors of Pehrsson *et al*. confirmed this issue), suggesting mixing of DNA and/or barcodes; Nielsen and Li because the two cohorts carry the same subject identifiers for 44 patients, so that a sample of one cohort under a donor’s identifier would count as another person; and Vincent because many of its samples hold mostly human DNA, measured as described below (Supplementary Note 1). Two rules removed an additional 14 donors (Supplementary Note 1), 8 whose query sample or only other sample takes part in a contamination event between two people at a rate above 5% (below) and 6 (all from Costea) whose nearest run of other people carries the reads of their own sample under another subject code, which leaves the 483 donors of the analysis.

### Contamination

CroCoDeEL[50] 1.3.1 was run with default settings on the species-level relative abundance table of each cohort from curatedMetagenomicData, with all the samples of that cohort. A donor was removed when its query sample, or its only other sample, took part, as source or target, in a contamination event between two people at a rate above 5%. The rate of an event is the estimate provided by CroCoDeEL: the share of the target that comes from the source (Supplementary Note 1). For Nielsen and Li, which carry the same subject identifiers for 44 patients, it was also run on their two tables merged to find events between the cohorts (Supplementary Fig. 4C).

### Human genome detection

For the queried run and the other sample of each of the 558 donors of the seven cohorts kept and Vincent (the 497 donors of the cohorts kept, before the two rules above, and the 61 donors of Vincent; 1,116 runs), the sketch was recomputed from the public unitigs of the run with sourmash 4.9.4 (31-mers, 1 in 1,000, as in the index), and the T2T-CHM13v2.0 and GRCh38.p14 genomes were sketched in the same way. The human share of a sample is the percentage of the hashes of its sketch that are in the sketch of either genome, and that of a donor is the higher of its two samples. The NCBI taxonomic analysis (STAT 2.1.0) of the same runs gave an independent human share. Within the 1,116 runs, the other sample of each donor was ranked by the Jaccard similarity of the sketches, with all hashes, without the human hashes and with these alone; ties count against the other sample (Supplementary Note 1).

### Index and queries

The service of Faure *et al*.[11] (https://similarity.logan-search.org/) was queried, one request at a time. It returns up to the 5,000 nearest runs (highest similarity to the query), down to a similarity of 0.05, by the estimated Jaccard similarity of the 31-mer sets of Logan assemblies[10], computed from a sample of 1 in 1,000 k-mers. The estimate only uses the presence or absence of k-mers and has a 95% confidence interval no wider than 0.06 for runs of a million k-mers or more, and narrower for larger runs[11]. The index covers the metagenomic runs of the open SRA up to December 2023, and the service lists 4,791,208 runs. Each request contained one public run accession.

### Constitution of the HGM set

The HGM set holds 291,881 runs, namely the 172,075 runs labelled human gut or faecal shotgun metagenome (Logan metadata; assay WGS), 13,232 other runs of curated stool samples whatever their label, 69,835 other runs among the 5,000 nearest of at least one of our 851 stool queries (of the 831 donors and of 20 more; Supplementary Note 1), and 36,739 other runs labelled gut or feces, all with a metagenomic library and with neither a non-human host nor another part of the body as source that a taxon or a short list of names reveals (ENA, November 2026; Supplementary Table 3). Supplementary Table 4 gives the numbers with other sets of runs.

### Ranks

The *other sample* of a donor is, among the donor’s other samples, the one with the nearest run to the query. Runs with a similarity of 0.99 or more (the query’s own sample and quasi-exact re-deposits) are removed from the list. The similarity of the other sample is that of its nearest run. The other sample has rank 1 when no run of other people in the HGM set has a higher similarity to the query, rank 2 when one such run has, and so on. Ties count in the donor’s favour. A donor is recovered at rank 1, and a donor whose other sample is not among the runs returned counts as not recovered. The consortium of HMP IBD also deposited runs of its participants in two other projects (PRJNA306874 and PRJNA389280). A run of these projects that the public metadata table of the consortium assigns to a donor counts as the donor’s own, so it is neither taken as the donor’s other sample nor counted as a run of other people.

### Recovery curve and extrapolation

Consider a pool of size *N*. It holds the donor’s other sample and *N −* 1 runs drawn at random without replacement from the HGM set of *M* = 291,881 runs. Suppose that among these *M* runs, there are *k* runs of other people more similar to the query than the donor’s other sample. The probability that the donor is recovered in the pool is the probability of drawing none of these *k* in a draw of size *N −* 1:

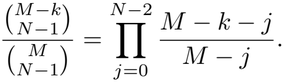

This probability is zero if *N −* 1 *> M − k*. The recovery rate *R*(*N*) is the mean over donors, evaluated on a grid of 70 log-spaced values from 2 to *M* rounded to the nearest integer (68 distinct sizes). Our calculated *R*(*N*) is a lower bound on the true value, as 15 donors do not have their other sample among the runs returned by the Faure *et al*. service (5,000 at most) and thus count as not recovered across all pool sizes. Supplementary Table 16 also reports curve fits on an upper bound assuming that, for these 15 donors, only the HGM runs returned in their list exceed the other sample in similarity (Supplementary Note 3). The gap between the two bounds decreases rapidly with *N* and becomes negligible by 1,000 runs (0.2 percentage points at *N* = 1,000, less beyond), defining the large-pool regime used for curve fitting.

To extrapolate beyond *M*, we used two complementary approaches (Supplementary Note 3). First, we fitted three scaling laws to the measured curve over the 33 pool sizes from 1,000 to *M*, clipping predictions to [0, 100]: the Pitman–Yor correctness model of Rocher *et al*.[20]—a two-parameter Bayesian scaling law parametrised by entropy (*h*) and tail complexity (*γ*) and fitted by log-weighted least squares—a straight line in log *N* [21] and a power law of the miss rate[22] (the share of unrecovered donors). Second, to avoid collapsing each donor’s set of similarities into a binary variable (recovered or not recovered), we fitted a donor-level peaks-over-threshold extreme-value model[45] directly to the *r* highest similarities of unrelated HGM runs to each query, selecting *r* by lowest root mean square error on thinned HGM sets. Above each donor’s threshold, excesses follow a generalised Pareto distribution, yielding the probability that each recovered donor remains at rank 1 as *N* grows beyond *M*.

Sensitivity, validation and uncertainty were assessed across all four models (Supplementary Note 3). Fit sensitivity was evaluated across five fit windows (*N ≥* 2, 10, 100, 1,000 and 10,000) for the curve-fitted models and five tail sizes (100 to 10,000 highest similarities, giving 83% to 92% at 8 *×* 10^9^ runs) for the extreme-value model (Supplementary Fig. 5 and Supplementary Tables 16 and 18). In a 10- to 100-fold thinning test predicting full-HGM recovery from thinned sets alone, mean errors range from *−*1.2 to +0.2 percentage points for the three curve-fitted models and from *−*0.07 to +0.04 percentage points for the extreme-value model (Supplementary Tables 16 and 18). Uncertainty intervals are the 2.5th and 97.5th percentiles of two-stage resamples (bootstrap) drawing the seven cohorts with replacement and then donors within each drawn cohort, refitting each model on every resample.

### Open-set test

To mimic a person absent from the index, the donor’s other samples were removed from the list of the 5,000 nearest runs of the query, so that the nearest remaining run of the HGM set counts as another person. The threshold is the similarity at which the share of these queries that reach it equals the share of donors whose other sample does not (12.2%, 59 of 483; a donor whose other sample is beyond the list counts as rejected). For the 15 donors whose other sample is not among the returned runs, the similarity of that sample to the query is not known, and they are not shown in Fig. 1H. The inset of Fig. 1H is the receiver operating characteristic curve of this test, that is, the share of donors accepted against the share of absent persons accepted at every threshold. Its area counts these 15 donors as the lowest similarities.

### Time between samples

The time between samples is the number of days from first collection (collection dates for HMP IBD), and ranks are computed against the same HGM set. In Fig. 1E the first sample takes the place of the other sample, and the donors are grouped by the days between their first and last samples into four classes (Supplementary Table 12), 30 days or less (129 donors, 126 of them from Mehta, 82 with both samples on the same day), 31 to 90 (138, mostly from Costea and Raymond), 91 to 180 (163, mostly from Mehta and Hansen) and 181 to 391 (53, mostly from HMP IBD). The 30-day subset holds the 354 donors in seven cohorts that have another sample at least 30 days from the query; the most similar of those samples takes the place of their other sample.

### Depth of the query

In Fig. 1F the depth is the number of bases of the queried run in the ENA, before any filtering; the other sample and the HGM set are those of Fig. 1B, and the two classes under 0.5 Gbp of Supplementary Table 13 are drawn as one.

### Antibiotics

In Raymond *et al*.[17], each of the 24 donors gave a stool sample on days 0, 7 and 90, and 18 of them took a course of cephalosporins after the sample of day 0. The curated metadata label the samples of days 7 and 90 of these 18 donors as cephalosporins and all the samples of the 6 other donors as control. In Fig. 1G a donor is treated (yes) when its last sample, the query, carries the label cephalosporins, and the other sample is the more similar of the samples of days 0 and 7. With the sample of day 0, taken before the course, in place of the other sample, the counts are the same.

## AI declaration

Claude (Anthropic), mainly the Sonnet 5.5, Opus 5.5 and Fable 5.2 models, was used under the authors’ direction to write part of the code and edit parts of the text, especially the Supplementary Notes. The authors take full responsibility for the content.

## Ethics

Only public data and a public resource were used. No attempt was made to name a person. The ethics committee *Éthique en Commun* (https://www.ethique-en-commun.org) was informed about this research.

## Data availability

All the sequencing data analysed are public (BioProjects of the donors of the seven cohorts kept, namely Mehta PRJNA354235, Costea PRJEB17632, Hansen PRJNA491335, Bengtsson-Palme PRJEB7369, Raymond PRJEB8094, Heintz-Buschart PRJNA289586 and HMP IBD PRJNA398089, and of the four cohorts left out, namely Pehrsson PRJNA300541, Nielsen PRJEB1220, Li PRJEB5224 and Vincent PRJNA297252). The runs of PRJNA306874 and PRJNA389280 were assigned to the participants of HMP IBD with the public metadata table of the consortium (hmp2_metadata_2018-08-20.csv, https://ibdmdb.org). The run accessions of each donor and of the HGM set, the answers of the search service to each query, the per-cohort aggregates and the per-donor tables of Fig. 1 (ranks and similarities) are in https://github.com/ggautreau/gut_microbiomes_privacy. The curated metadata are those of curatedMetagenomicData as of 1 October 2026, and the human genomes are T2T-CHM13v2.0 (GCF_009914755.1) and GRCh38.p14 (GCF_000001405.40). Source data are provided with this paper.

## Code availability

Scripts and the reproduction package are available at https://github.com/ggautreau/gut_microbiomes_privacy. The databases of sketches of the Logan assemblies are described at https://github.com/RolandFaure/SRA-metagenome-sketches-databases.

## Supplementary information

Supplementary Notes 1 to 4, Supplementary Figures 1 to 6 and Supplementary Tables 1 to 18.

## Acknowledgements

This work received state aid managed by the National Research Agency under France 2030 with references ANR-24-PESA-0003 (Cloud4SAMS), ANR-11-INBS-0013 (PIA1 RENABI-IFB), and ANR-21-ESRE-0048 (PIA3 ESR/Equipex+ MUDIS4LS).

We acknowledge Mahendra Mariadassou, Pierre Nicolas, Nathalie Gandon (INRAE Data Protection Officer), and Bogdan Mirauta for their thoughtful comments during the preparation of the manuscript.

## Declarations

- Funding: State aid managed by the National Research Agency under France 2030 (ANR-24-PESA-0003, ANR-11-INBS-0013 and ANR-21-ESRE-0048; see Acknowledgements).
- The authors declare no competing interests.
- Author contributions: G.G. conceived the study, contributed to funding acquisition, performed the queries and analyses, generated the figures, provided expertise in data protection law, wrote the initial manuscript, and supervised its editing. G.K.K.K. contributed to the mathematical modelling of the recovery curves, reviewed and edited the manuscript. N.P. raised the research question, led the Cloud4SAMS funding acquisition and reviewed the manuscript. R.F. designed the sketch index of the SRA, suggested analyses, estimated the human share of the runs (Supplementary Note 1), and reviewed and edited the manuscript. All authors approved the final version.

## Notes

### Competing Interest Statement

The authors have declared no competing interest.

